# Olfactory fear learning induces acquired and heritable odor-evoked noradrenergic responses

**DOI:** 10.64898/2026.12.07.772040

**Authors:** Thiago Arzua, Catherine Parkin, Bianca Jones Marlin

**Author notes:** Correspondence (B.J.M.).

## Abstract

Olfactory sensory neurons are susceptible to a heritable biasing of their olfactory receptor identities, whereby odor-shock conditioning in a parent mouse induces an increase in the number of conditioned-odor-encoding neurons in their naïve offspring. Here, we show that olfactory fear learning in one generation alters noradrenaline signaling in the next. Using fiber photometry, we find that cerulean-olfactory circuitry reflects the parents’ learning of the aversive odor in the form of increased locus coeruleus activity and increased noradrenaline release in the olfactory bulb upon re-exposure. Remarkably, offspring of conditioned mice also show increased noradrenaline signaling in their olfactory bulb in response to their parents’ conditioning odor. We further demonstrate that increases in the number of odor-encoding neurons alone is neither necessary nor sufficient to induce increased noradrenergic responses. Optogenetic silencing of the locus coeruleus during parental conditioning abolished the odor-evoked noradrenergic increase, as well as the increase in conditioned-odor-encoding neurons. In addition, offspring for either opto-inhibited or control parents still have an odor-evoked increase in olfactory noradrenaline, with no differences in the number of odor-encoding neurons. Together, our findings constitute the first evidence of an acquired and heritable phenotype impacting the noradrenergic system.

---

Salient experiences can lead to intergenerationally inherited epigenetic phenotypes. In particular, environmental stressors such as metabolic stress ^1,2^, chronic stress ^3,4^, and fear learning ^5–8^ are known to impact the physiology and behavior of future offspring. While these phenomena lack a clear overlapping mechanism, they converge on the processing of aversive environmental information and transmission to the next generation through the gametes. Thus, the physiological and behavioral consequences of this mode of inheritance for the next generation are an area of active research. Earlier studies have shown stable stress-induced inherited phenotypes in the forms of such as altered food intake ^9^, or pathogen avoidance ^10^. In mice, one such study found that chronic stress in a parent led to diminished reactivity of the offspring’s hypothalamic–pituitary–adrenal axis but no behavioral changes ^4^. Our lab and others have shown that olfactory fear learning by a parent shifts the neuronal representation of the conditioned odor in their offspring; however, the behavioral changes in the next generation are markedly more nuanced than their parent’s ^5–8^. A causal link between the epigenetic transmission of acquired traits and their neurobiological and behavioral relevance to the generation inheriting them is paramount in determining the prominence of these phenomena in biology, evolution, and human health.

Given its structure and ethological importance, the mammalian olfactory system provides an excellent opportunity to investigate the connections between sensory processing and plasticity. Olfactory sensory neurons (OSNs) regenerate throughout an animal’s lifetime, originating from a population of stem cells in the main olfactory epithelium and differentiating through a process by which the maturing OSN is forced to express a single olfactory receptor gene ^11,12^. Odors bind to different olfactory receptors with different affinities, such that any particular odor activates a unique population of OSNs in the main olfactory epithelium (MOE) and a unique set of glomeruli in the olfactory bulb (OB). These proprieties of the olfactory system have allowed our lab and others to demonstrate that olfactory fear conditioning changes the number of conditioned-odor-specific OSNs in the MOE ^13^, even in the naïve offspring of conditioned mice ^5–8^.

Despite this heritable increase in the number of conditioned-odor-specific OSNs, we observed that while parents (F0) robustly avoid their conditioned odor, their offspring (F1) does not avoid, instead showing more nuanced behavioral responses. We hypothesize that these nuanced responses originate from a difference in internal state in the offspring of conditioned mice. Seeking to test this hypothesis, we set out to characterize the role of the neuromodulator noradrenaline in olfactory fear conditioning. Noradrenaline (NE, also known as norepinephrine) is an essential neurotransmitter and neuromodulator principally produced in the brain by the locus coeruleus (LC) ^14,15^. The LC-NE system projects widely throughout the central nervous system, and is associated with a breadth of functions ^15,16^, including arousal ^17^, sleep ^18^, attention ^19^, stress responses ^20^, behavioral flexibility ^21^, and, crucially, sensory plasticity ^22^. In the auditory system, for instance, a single pairing of LC-NE stimulation to a specific tone can lead to plasticity lasting multiple days ^23^. Similarly, studies have linked auditory stimulation and adult neurogenesis in the dentate gyrus through the LC ^24^. Notwithstanding further examinations ^25–27^, the relationship between the LC-NE system and neurogenesis remains incompletely understood, especially in the context of experience-dependent OSN neurogenesis.

LC activity has been shown to play a role in odor detection ^28^, discrimination ^29^, and learning ^30^. Notably, LC-NE neurons can influence olfaction at the level of OSNs, suppressing the inputs from those cells into the olfactory bulb, by potentially impacting the signal-to-noise ratio of odor processing ^31,32^. While these studies have examined the role of NE in olfaction, and a different body of work has focused on NE in the context of stress, little is known about the role of LC-NE signaling in olfactory fear learning.

Here, we examine the interface between olfactory fear conditioning and NE modulation in mice undergoing conditioning, as well as in their offspring. We use fiber photometry to first show that LC-NE responds dynamically in parents undergoing olfactory fear learning, gradually increasing its activity (LC) and output (NE) throughout the conditioning. Three weeks after conditioning, when re-exposed to their conditioning odor, mice have a robust odor-evoked noradrenergic response. Notably, when the offspring of conditioned mice are exposed to their parent’s conditioned odor, they show a distinct odor-evoked noradrenergic response. We then dissect the relationship between increased noradrenergic signaling and increased number of odor-specific OSNs, demonstrating that an increase in the number of specific OSNs is neither necessary nor sufficient to induce increased noradrenergic responses. Using inhibitory optogenetics, we demonstrate that LC activity during parental fear conditioning is necessary for both the increased noradrenaline signaling, as well as in the increase in conditioned-odor-specific OSNs in the same generation, but it does not impact their offsprings phenotype. Our results demonstrate the first evidence of an acquired and heritable phenotype directly affecting the noradrenergic system.

## RESULTS

### Fear conditioning induces a dynamic and persistent change in olfactory noradrenergic signaling

To characterize the activity of LC and fluctuation in NE levels both during and after olfactory fear conditioning, we used fiber photometry with the newest generation of NE sensors. Male and female *Dbh^cre^* mice were injected with the Cre-dependent GCaMP8f ^33^ in the LC, and a constitutive NE sensor GRAB_NE2h_ (pAAV9-hSyn-GRAB_NE2h ^34^) in the olfactory bulb (specifically targeting the granule cell layer) and immediately implanted with a fiber optic cannulae in the same region. To avoid crosstalk between the sensors, injections and implantations were done contralaterally. Following three weeks of recovery, mice underwent three days of olfactory fear conditioning using 10% v/v acetophenone as previously described ^8^ (**Fig. 1A**). We first observed sharp responses to each foot shock in the GRAB_NE2h_ responses in the bulb, as well as LC activity. While this shock response was present both in paired and unpaired mice, on days 2 and 3 of conditioning, paired mice had a significantly higher response during odor presentation when compared to unpaired controls (**Fig. 1B-G**, two-way ANOVA, group x day, Tukey test for multiple comparisons, p < 0.05). Our group and others demonstrated ^5,8,13^ that three weeks after olfactory fear conditioning, mice have a significant shift in the number of OSNs expressing the olfactory receptor associated with their conditioning odor. Using that same time point, we next examined how the noradrenergic system responds to being re-exposed to the conditioning odor. In the same context as their conditioning, we exposed mice to the conditioning odor for 5 different trials of 10 s each with no foot shock and found that both LC activity and NE levels in the olfactory bulb were consistently increased in the paired mice when compared to their unpaired controls (**Fig. 1H-K**, unpaired t-test, p < 0.01).

**Figure 1.**
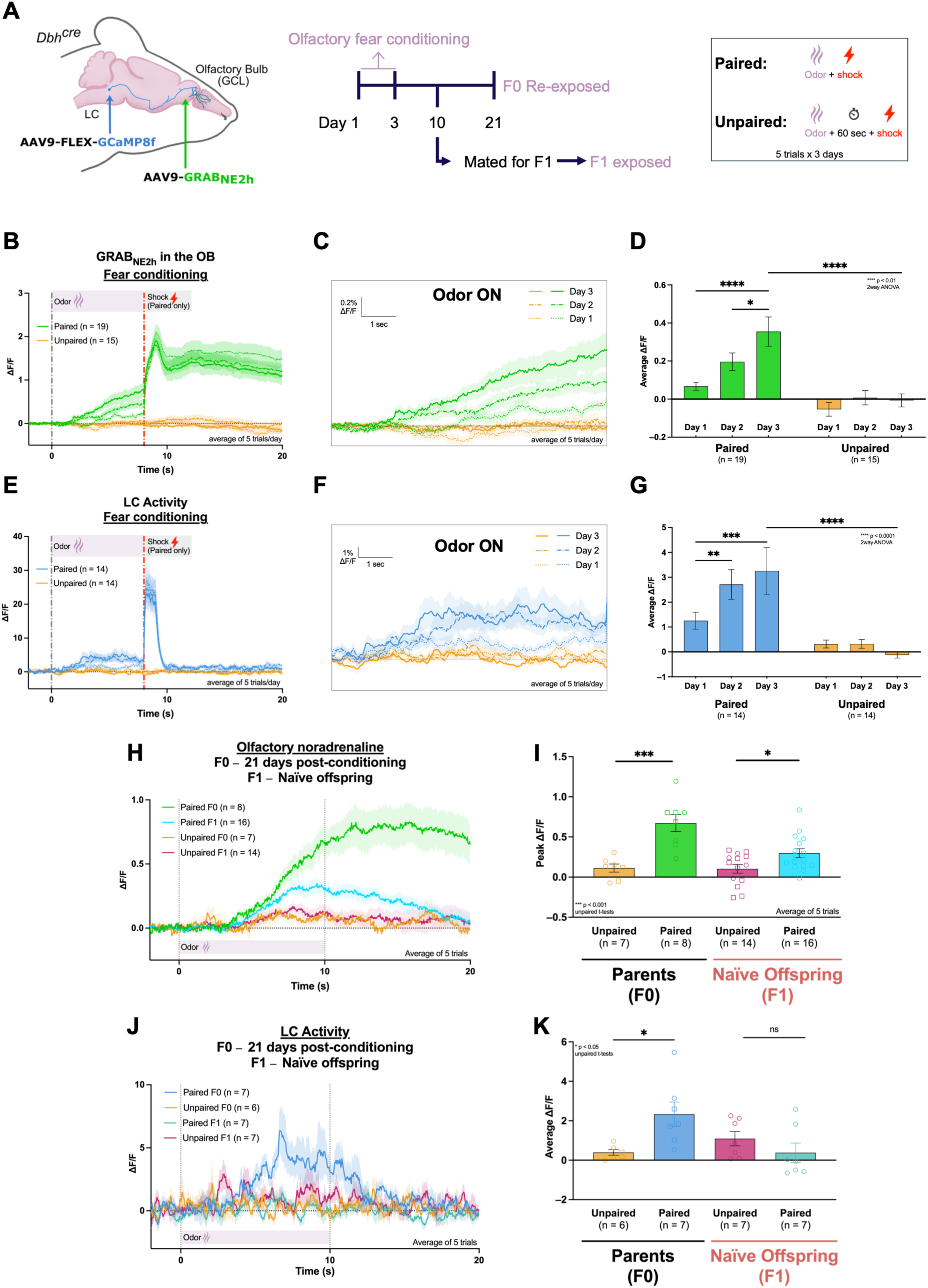
Fear learning leads to an acquired (F0) and heritable (F1) increase noradrenergic signaling. A) Schematic of experimental design and timeline. B) Olfactory noradrenaline as measured by GRABNE2h in the granule cell layer (GCL) of the olfactory bulb (OB) during olfactory fear conditioning. Trace graph shows average of five trials/day for three consecutive days (dotted = day 1, dashed = day 2, solid = day 3) for unpaired (n = 7, in orange) and paired (n = 13, in green) F0/parent mice, shaded area represents SEM per individual mouse. C) Zoom in of the trace graph highlighting only the period when the odor is on. D) Bar plot showing the significant difference of average ΔF/F during the odor presentation for both groups over the three days of conditioning (ANOVA, group x day, Tukey test for multiple comparisons, ** p < 0.01). E) Activity of the locus coeruleus (LC) measured by FLEX-GCaMP8f during olfactory fear conditioning. Trace graph shows average of five trials/day for three consecutive days (dotted = day 1, dashed = day 2, solid = day 3) for unpaired (n = 6, in orange) and paired (n = 7, in blue) F0/parent mice, shaded area represents SEM per mouse. F) Zoom in of the trace graph highlighting only the period when the odor is on. G) Bar plot shows the significant difference of average ΔF/F during the odor presentation for both groups over the three days of conditioning (ANOVA, group x day, Tukey test for multiple comparisons, * p < 0.05). H) Olfactory noradrenaline as measured by GRABNE2h during either re-exposure after three weeks (F0), or naïve offspring’s (F1) first five exposures. Trace graph shows average of five trials for paired F0 (n = 8, in green), paired F1 (n = 16, in light blue), unpaired F0 (n = 7, in orange), and unpaired F1 (n = 14, in maroon), shaded area represents SEM per individual mouse. I) Bar plot shows the significant difference between paired F0 x unpaired F0 (student t-test, *** p < 0.001) and paired F1 x unpaired F1 (student t-test, *** p < 0.05) as measured by the peak ΔF/F during the odor presentation. Square symbols represent male mice, and circles represent female mice. J) LC activity during either re-exposure after three weeks (F0), or naïve offspring’s (F1) first five exposures. Trace graph shows average of five trials for paired F0 (n = 7, in blue), paired F1 (n = 7, in teal), unpaired F0 (n = 6, in orange), and unpaired F1 (n = 7, in maroon), shaded area represents SEM per individual mouse. K) Bar plot showing the significant difference between paired F0 x unpaired F0 (student t-test, *** p < 0.001) and the comparison paired F1 x unpaired F1 (student t-test, ns, not significant) as measured by the average ΔF/F during the odor presentation. Square symbols represent male mice, and circles represent female mice.

### Naïve offspring (F1) of paired mice have increased noradrenergic responses to the conditioning odor

Knowing that a shift in the number of odor-specific OSNs following olfactory fear learning is a heritable phenotype, we then asked whether naïve offspring (F1) of paired parents (F0) exhibit changes in their noradrenergic systems when exposed to their parents’ conditioning odor. Male mice were conditioned as described above and mated with naïve females ten days after the start of conditioning. Breeder pairs were separated after five days to avoid interaction between conditioned mice and their offspring. F1 mice between 6-8 weeks of age underwent injections and implantations as above to record both LC activity, as well as GRAB_NE2h_ responses in the olfactory bulb. F1 mice from either unpaired or paired parents were then exposed to the same conditioning odor as their parents for 5 different trials of 10 s each. Naïve F1 from paired mice showed an increased olfactory noradrenergic response, as measured by GRAB_NE2h_, to the odor when compared to unpaired controls (**Fig. 1H-I**, unpaired t-test, p < 0.05). This increase was most prominent in the bulb and not reflected at the cell body level of LC neurons (**Fig. 1J-K**). Taken together, our results are, to our knowledge, the first evidence of an acquired and heritable phenotype directly impacting the noradrenergic system. To better understand the neurobiological significance of these findings, we also examined serum levels of corticosterone both in parents being re-exposed to their conditioning odor, as well their naïve offspring either at baseline or after exposure to their parents’ conditioning odor. We saw no significant difference across unpaired and paired F0, or in their corresponding F1 (**Sup. Fig. 1**).

### Increased noradrenergic responses are decoupled from increased number of odor-specific OSNs

Given that both the number of odor-specific sensory neurons and odor-evoked noradrenergic responses are acquired and heritable, we sought to better understand the coordination of these two phenotypes. First, we re-exposed F0 mice to their conditioning odor at an earlier time point, asking whether three weeks in which new odor-specific OSNs born and mature are necessary for the development of a noradrenergic response. Male and female *Dbh^cre^* mice underwent the same dual injection and implantation as before, using GCaMP8f in the LC and GRAB_NE2h_ in their OB. After recovery and conditioning, we re-exposed them to their odor on the first day after conditioning (**Fig. 2A**). The responses of paired mice at day 4, as measured both by LC activity (**Fig. 2B**), or by olfactory noradrenaline (**Fig. 2C**) were comparable to mice exposed three weeks after conditioning (**Fig. 1D and 1E**). These data show that a heightened noradrenergic response acquired after olfactory fear conditioning does not depend on increased numbers of odor-specific OSNs.

**Figure 2.**
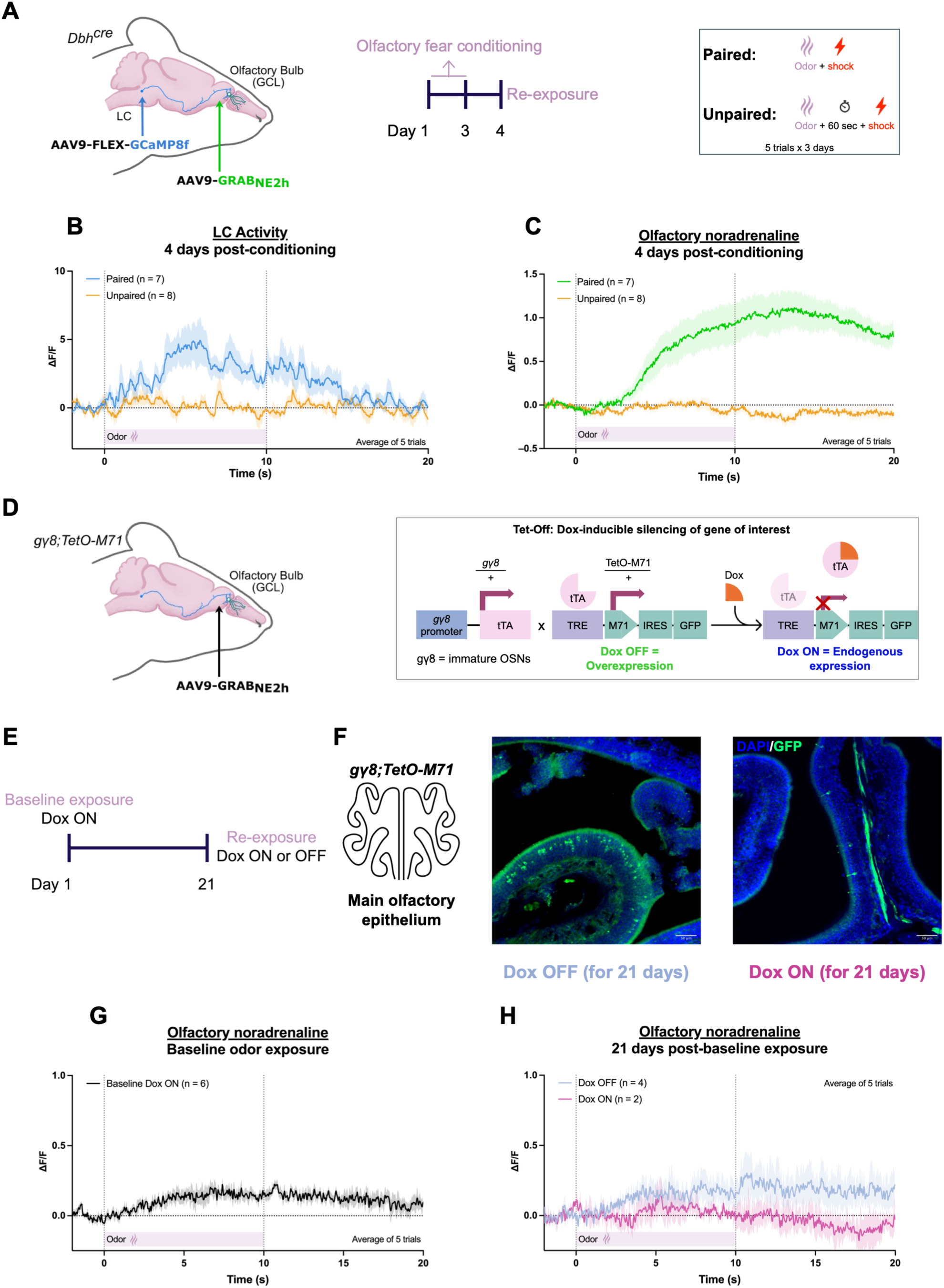
Increased numbers of odor-specific OSNs are neither necessary nor sufficient to drive an increased odor-evoked noradrenergic response. A) Schematic of experimental design and timeline for re-exposing mice at day 4. B) LC activity during re-exposure at day 4. Trace graph shows average of five trials for paired (n = 7, in blue), and unpaired mice (n = 8, in orange), shaded area represents SEM per individual mouse. C) Olfactory noradrenaline as measured by GRAB_NE2h_ in the granule cell layer (GCL) of the olfactory bulb (OB) during re-exposure at day 4. Trace graph shows average of five trials for paired (n = 7, in green), and unpaired mice (n = 8, in orange), shaded area represents SEM per individual mouse. D) Schematic of the genetic construct and logic behind the doxycycline (Dox)-inducible tetO-M71 system. E) Timeline for baseline, and re-exposure of tetO-M71-GFP; gg8-tTa mice either ON or OFF dox. F) Diagram and immunostaining of the differences between dox OFF and dox ON tetO-M71-GFP; gg8-tTa mice, showing the overexpression of M71 OSNs in the absence of dox, and normal expression with dox. G) Olfactory noradrenaline as measured by GRAB_NE2h_ in the OB of mice being exposed to acetophenone at baseline. Trace graph shows average of five trials for all (n = 6) mice, shaded area represents SEM per individual mouse. H) Olfactory noradrenaline traces of mice either ON or OFF dox three weeks after their initial exposure.

Furthermore, we investigated whether an artificial increase in OSN numbers, in the absence of a foot shock, is sufficient to cause a similar increase in noradrenergic response. To that end, we used a Tet-Off doxycycline-inducible gene expression system with the specific olfactory receptor activated by the conditioning odor in mind ^35^. Briefly, *tetO-Olfr151(M71)-IRES-GFP* mice developed in house were crossed with *Gγ8(gg8)-tTA* mice ^36^, to generate a line that, at baseline, overexpresses the M71 olfactory receptor (**Fig. 2D**). That overexpression can then be controlled (Tet-Off) by doxycycline treatment (6g/kg, for 3 weeks), bringing mice back to endogenous levels of M71 expression (**Fig. 2E**). We first characterized the expression of M71 in this model by extracting and imaging MOEs of tetO-M71-GFP^*/+^; gg8^*/+^ mice after they were treated or not with doxycycline for three weeks (**Fig. 2F**). Following that confirmation, we then used fiber photometry and the GRAB_NE2h_ sensor in the OB of mice that had been Dox ON for at least three weeks and recorded their baseline response to 10% v/v acetophenone. Mice were then separated into Dox ON and Dox OFF groups, and following another three weeks, they were re-exposed to the same odor (**Fig. 2G-H**). We observed no robust odor-evoked noradrenergic response at baseline, nor in any of the two groups upon re-exposure. These findings indicate that an increase in the number of odor-specific OSNs alone is not sufficient to induce changes in noradrenaline signaling in the olfactory bulb.

### Pre-exposure to different odors abolishes the persistent odor-evoked noradrenergic responses

There is ample evidence that latent inhibition, i.e. unreinforced exposure to a stimulus prior to conditioning attenuates the acquisition and retention of that learning ^37,38^. Based on our results, we next tested whether latent inhibition could also impact odor-evoked noradrenergic responses. Wild-type mice were injected with GRAB_NE2h_ and implanted with a fiber optic cannula as previously described. After recovering, they underwent five consecutive days of odor exposure, with each day consisting of five presentations of a single odor, with 120 s of intertrial interval (**Fig. 3A**). The odors presented were, in order: menthanone, isopentyl acetate, 2-hexanone, 2,4-dimethylacetophenone, and acetophenone, each at a 1% v/v. At baseline, we observed very little odor-evoked noradrenergic responses with no statistical difference between any of the odors (**Fig. 3B-C**, one-way ANOVA, n = 9). Mice then underwent olfactory fear conditioning as described above, with 10% v/v acetophenone as the conditioning odor (paired n = 5, unpaired n = 4). Three weeks following conditioning, mice were re-exposed to all odors. When comparing between the different odors, neither paired (**Fig. 3D-E**, one-way ANOVA, n = 5) nor unpaired mice (**Fig. 3F-G**, one-way ANOVA, n = 4) had any significant difference in their noradrenergic response. The only noticeable response, albeit not statistically significant, was that paired mice had a slightly increased odor-evoked response to 2,4-dimethylacetophenone, when compared to unpaired controls. These data show that noradrenergic signaling also has a direct relation to the learning mechanisms associated with latent inhibition.

**Figure 3.**
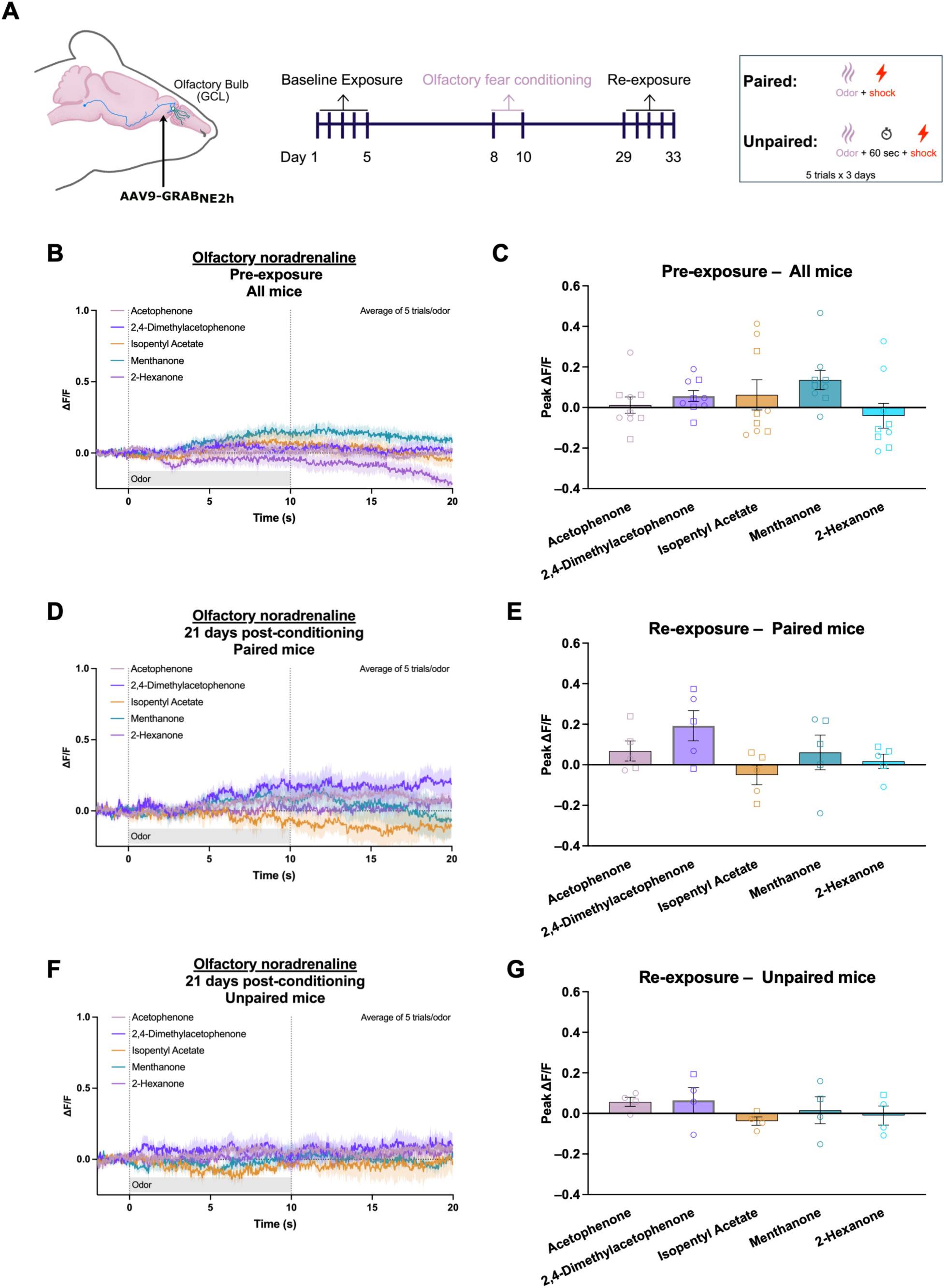
Parental noradrenergic responses reflect latent inhibition. A) Schematic of experimental design and timeline for testing latent inhibition in noradrenergic responses. Mice were exposed to five different odors (Menthanone, isopentyl acetate, 2-hexanone, 2,4-dimethylacetophenone, and acetophenone) at baseline, then underwent three days of olfactory fear conditioning with 10% v/v acetophenone, and three weeks later they were re-exposed to the same five odors. B) Baseline olfactory noradrenaline responses to each odor, measured via GRAB_NE2h_. Traces represent the average of five trials and shaded lines the SEM. C) Quantification of peak ΔF/F during baseline odor exposure reveals no statistical difference in noradrenaline release (one-way ANOVA, n = 9, p > 0.05) D) Olfactory noradrenaline responses to each odor, measured via GRAB_NE2h_ of paired mice specifically. Traces represent the average of five trials and shaded lines the SEM. E) Quantification of peak ΔF/F during re-exposure to the different odors, showing no statistical difference in noradrenaline release in paired mice (one-way ANOVA, n = 5, p > 0.05) F) Olfactory noradrenaline responses to each odor, measured via GRAB_NE2h_ of unpaired mice specifically. Traces represent the average of five trials and shaded lines the SEM. G) Quantification of peak ΔF/F during re-exposure to the different odors, showing no statistical difference in noradrenaline release in paired mice (one-way ANOVA, n = 4, p > 0.05)

### Global LC inhibition decreases noradrenergic responses during fear conditioning and re-exposure

To better understand the necessity of LC-NE signaling for olfactory plasticity, we used a combination of optogenetic inhibition of LC activity with GRAB_NE2h_ recording. The LC of *Dbh^cre^* mice were bilaterally injected with either a control virus (AAV1-hSyn-DIO-EGFP) or the inhibitory opsin eOPN3 (AAV1-hSyn1-SIO-eOPN3-mScarlet-WPRE ^39^), and fibers were implanted. The OB of the same mice were also injected with GRAB_NE2h_ and fibers were implanted. Following recovery, mice underwent the conditioning paradigm described above, but with a 635 nm laser on five seconds before the first odor (**Fig. 4A**). Importantly, the two groups both underwent odor-shock pairing, i.e. both groups are paired, with one group having their LC silenced during the conditioning. During the three days of conditioning, mice that had their LC optogenetically silenced (Paired/LC inhibited) had a significantly lower response to each individual foot shock and did not exhibit a predictive response as observed in the controls (Paired/Control) (**Fig. 4B**). Three weeks after their conditioning, both groups were re-exposed to their conditioning odor, with no foot shock or LC inhibition. Mice whose LC was previously inhibited during conditioning had a significantly lower GRAB_NE2h_ response when compared to the control group (**Fig. 4C-D**, unpaired t-test, p < 0.01). This demonstrates that LC activity during conditioning is necessary for the persistent noradrenergic changes induced by fear learning.

**Figure 4.**
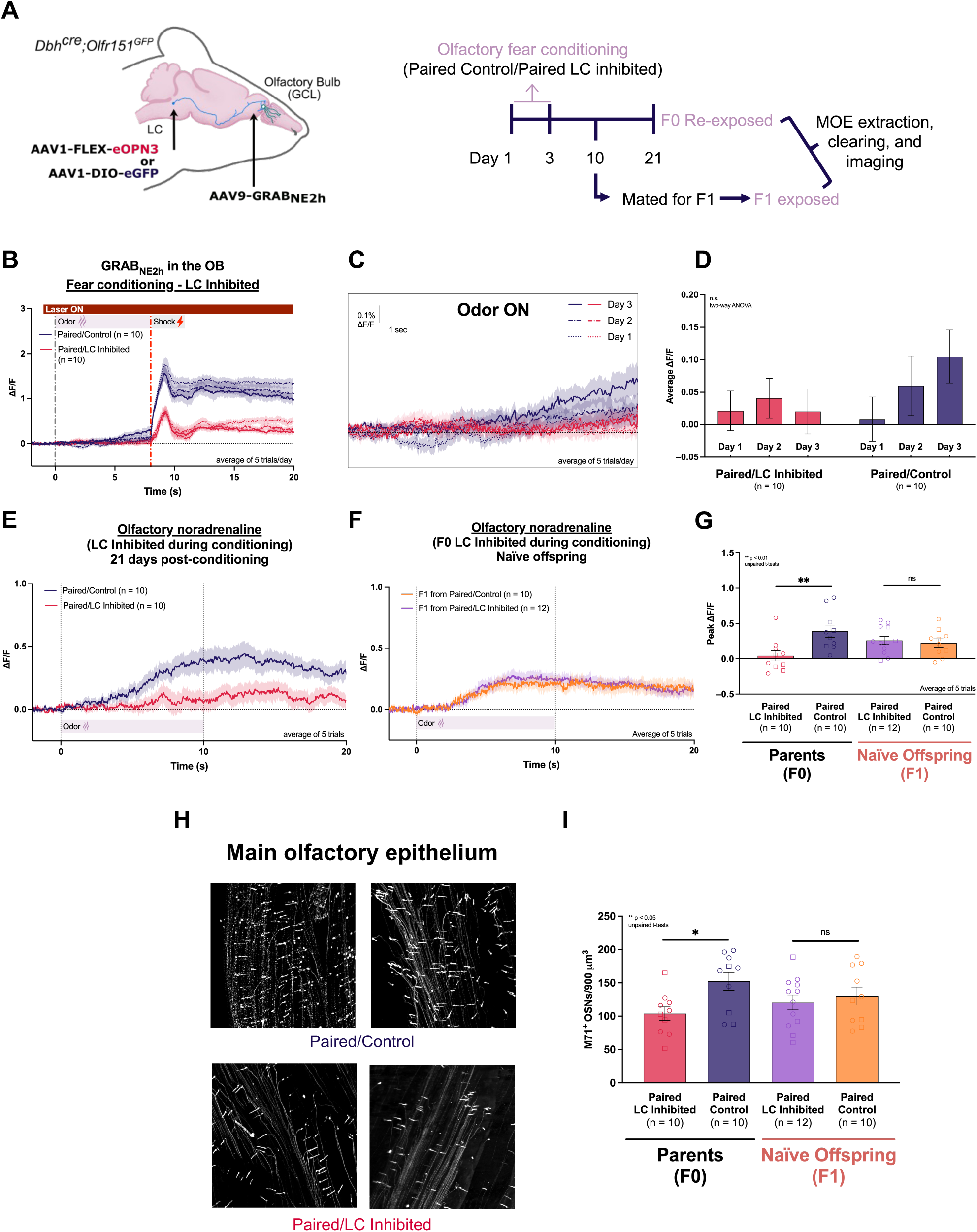
Optogenetically inhibition of LC-NE neurons during parental fear conditioning decreases olfactory plasticity in parents but not their offspring. A) Schematic of experimental design and timeline for LC inhibition during F0 olfactory fear conditioning, with F0 undergoing a re-exposure, and F1 an exposure, and both and having their main olfactory epithelia (MOE) cleared for cell counting immediately afterwards. B) Olfactory noradrenaline as measured by GRAB_NE2h_ during olfactory fear conditioning for paired mice either from the control (GFP injected) mice, or LC inhibited (eOPN3) mice. Trace graph shows average of five trials/day for three consecutive days (dotted = day 1, dashed = day 2, solid = day 3) for paired/control (n = 10, in dark blue) and paired/LC Inhibited (n = 10, in red) mice, shaded area represents SEM per individual mouse. C) Zoom in of the trace graph highlighting only the period when the odor is on. D) Bar plot showing the difference of average ΔF/F during the odor presentation for both groups over the three days of conditioning (ANOVA, group x day, Tukey test for multiple comparisons, ns, not significant). E) Olfactory noradrenaline as measured by GRAB_NE2h_ during the re-exposure to the conditioning odor after three weeks. Trace graph shows average of five trials for paired/control (n = 10, in dark blue), paired/LC Inhibited (n = 10, in red), shaded area represents SEM per individual mouse. F) Olfactory noradrenaline as measured by GRAB_NE2h_ during exposure of naïve offspring of paired mice that were either in the control group (n = 10, in beige) or LC Inhibited group (n = 12, in purple). Trace graph shows average of five trials; shaded area represents SEM per individual mouse. G) Bar plot showing the significant difference between paired/control F0 x paired/LC inhibited F0 (student t-test, ** p < 0.01) and the comparison between F1 from paired/control x F1 from paired/LC inhibited (student t-test, ns, not significant) as measured by the average ΔF/F during the odor presentation. Square symbols represent male mice, and circles represent female mice. H) Example images of a cleared main olfactory epithelium (MOE) imaged at 5X magnification on the SLICE (MBF Bioscience) light sheet microscope. Each image represents an example “cube” 900 µm^3^ from either Paired/Control (top) and Paired/LC inhibited (bottom) mice. I) Bar plot showing the significant difference between the two parental groups across their whole MOE (student t-test, * p < 0.05, n = 10, with no difference between the two offspring groups (student t-test, ns not significant, n = 10-12). Square symbols represent male mice, and circles represent female mice.

### Parental (F0) LC inhibition does not impact offspring’s odor-evoked noradrenergic response or increased OSN expression

Fear learning in the parental generation elicited an odor-evoked noradrenergic response both three weeks later, as well as a response in their naïve offspring. Knowing that suppressing LC-NE activity during conditioning abolished the response in parents, we next asked whether that suppression would also hinder the transmission of this phenotype to their offspring. Dbh^cre^ mice were crossed with Olfr151-IRES-tauGFP (M71-GFP ^40^) to generate M71-GFP homozygous/Dbh^cre^ heterozygous mice. This genotype allows for both the LC-specific expression of inhibitory opsins, as well as labelling of the olfactory receptor activated by the conditioning odor. Male M71-GFP/Dbh^cre^ mice underwent the same paradigm described above, with one group having their LC-NE inhibited during conditioning. Ten days later, they were mated with naïve M71-GFP homozygous female mice and separated after five days. When at least six weeks of age, their offspring were then injected with GRAB_NE2h_ and had a fiber implanted in the OB. Following recovery, naïve offspring of either Paired/LC inhibited mice or Paired/Control mice were exposed to their parent’s conditioning odor (**Fig. 4A**). Surprisingly, we still observed an odor-evoked increase in GRAB_NE2h_ in both groups, with no statistical differences between them (**Fig. 4E-F**, unpaired t-test).

### LC inhibition during conditioning alters OSN prevalence in parents (F0), but not their offspring (F1)

Next, we used the same optogenetic inhibition paradigm to examine the role of LC-NE signaling in the relative number of odor-specific OSNs. Male and female M71-GFP/Dbh^cre^ mice were then randomly divided into either Paired/LC inhibited or Paired/Control groups, injected and implanted with the same combination of inhibitory opsin and GRAB_NE2h_ as above, and underwent three days of paired olfactory fear conditioning. Three weeks later, the mice were perfused, and their MOE were cleared for light sheet microscopy. Individual M71 OSNs were counted by an experimenter blinded to group identities (**Fig. 4G**). Paired mice that had their LC-NE inhibited during olfactory fear conditioning had a significantly lower number of M71^+^ OSNs compared to control paired mice (**Fig. 4H**, unpaired t-test, p < 0.05). Interestingly, this effect was specific to the most anterior portions of the zone where M71 is often expressed (**Sup. Fig. 2**, unpaired t-test, p < 0.05). These results show that LC-NE is not only necessary for persistent changes in neuromodulatory tone after fear learning, but also for changes in the number of odor-specific OSNs. Following this observation, we examined the MOE of the F1 mice from either Paired/LC inhibited or Paired/Control parental groups. We saw no differences between groups in number of M71^+^ cells in their olfactory epithelia (**Fig. 4I**, unpaired t-test). This was independent of anteroposterior positioning **(Sup. Fig. 2)**. These data suggest that while LC-NE signaling is necessary for plasticity observed in one generation, it is not necessary for the transmission of that phenotype.

## DISCUSSION

Here, we present evidence that fear learning by a parent can directly impact the noradrenergic system of their offspring. Our findings indicate that olfactory fear conditioning alters normal LC-NE function in the parental generation during the conditioning period, as well as three weeks later, and part of that alteration is also expressed in their naïve offspring in the form of odor-evoked increases in noradrenaline in the olfactory bulb. We furthermore show evidence that latent inhibition, an important aspect of fear learning, also has a significant impact on the noradrenergic responses we observe in the parental generation. Moreover, we show evidence that an increase in the number of odor-specific OSNs is neither necessary nor sufficient to drive an increased odor-evoked noradrenergic response. This decoupling of two phenotypes present across generations can also help parse out the mechanisms behind this phenomenon. Notably, inhibition of LC-NE during the conditioning period abolished plasticity – in the form of increased NE and altered number of OSNs – in one generation, but not in the next. Together, our results demonstrate a novel modality of acquired phenotypes that can be inherited, highlighting the importance of neuromodulatory circuits in this phenomenon.

The LC-NE is one of several brainstem neuromodulatory systems with wide projections throughout the brain. While initially thought to behave as classical neurotransmitters, these neuromodulatory systems have complex effects that challenge simple models ^41^. An example of this complexity is the local regulation of dopamine (DA) microcircuitry, where mechanisms for modulation include the release of DA independent of cell body activation ^42,43^. Similar effects have been recently observed in the noradrenergic system, albeit with its own mysteries. Low-intensity visual stimuli can be fully integrated within LC-NE terminals in the primary visual cortex, potentially through an astrocytic pathway ^44^. Moreover, intricate mechanisms regulate NE signaling *in vivo* even away from the cell body of LC neurons, likely through a combination of adrenergic receptors (ARs) and the NE reuptake transporter modulation ^45^. All three main subtypes of ARs (α1, α2, and β) are expressed in the olfactory bulb ^46^, although how olfactory fear conditioning affects their expression is unknown. Thus, while the puzzling disconnection we observed between the naïve offspring mice’s GRAB_NE2h_ response and their LC activity requires more experiments to be deciphered, the field of catecholamine modulation provides several examples of similar local regulation that could contribute to this phenotype.

Importantly, in the final stages of preparing this manuscript, a study was published showing that while GRAB_NE2h_ responses are highly specific to NE *in vitro*, that might not be the case *in vivo*, where they seem to be influenced by local innervation ^47^. This, in addition to a growing body of evidence that LC also co-releases DA ^48–51^, add a layer of complexity to a potential mechanism. Insofar as our results go, however, we see a drastic decrease of GRAB_NE2h_ signal when LC is inhibited, pointing towards specificity to NE, at least in case of olfactory fear conditioning. This does not preclude models in which other neuromodulators, DA included, play a role in this behavior. In fact, recent evidence shows that LC-NE neurons compute reward prediction errors, a measure of learning long associated to dopaminergic regions of the brain ^52,53^. Furthermore, the olfactory bulb has a rich presence of dopamine producing neurons, and their role in olfactory fear learning is unclear. Altogether, these new findings underscore both excitement and the need for more studies linking the activity of neuromodulatory centers to learning.

Our findings represent, to our knowledge, the first causal examination of the role played by LC-NE in olfactory fear conditioning in adult mice. We observed a form of entrainment of LC-NE throughout the three days of conditioning, and the necessity of that signaling to cause a change in OSN expression pattern, as well as a persistent NE response three weeks later. Although beyond the scope of this manuscript, it is still crucial to understand how this entrainment takes place, especially as it relates to the differences in odor-evoked behavior our lab has shown between conditioned parents and their offspring ^8^. Alongside the potential postsynaptic changes we postulate above, there is also evidence that different modes of LC activation can differentially encode valence. In rats, a 25 Hz tonic optogenetic activation of LC induced odor aversion, while 10 Hz phasic stimulation induced odor preference ^54^. In mice, similar frequencies (10 and 20 Hz) bidirectionally modulate the excitability of mitral cells in the olfactory bulb *in vivo* ^55^. Given that the only difference between paired and unpaired mice in our studies is the addition of 60 seconds between the odor and the foot shock, it will be interesting to examine the changes, if any, in intrinsic electrophysiological proprieties of either LC itself or the cells receiving these inputs.

One of the motivating questions driving our study was the neurobiological relevance of an acquired and heritable increase in OSN numbers. Our findings in altered LC-NE signaling point towards the inheritance not of the negative valence of the conditioning odor, vis-à-vis the more nuanced behaviors observed in F1 mice, but of the salience of the stimulus. Indeed similar models have been proposed, in which the inheritance of this salience imparts an increased window of potential learning ^7^. It is important to note that in their case the phenomenon was restricted to female F1 mice, while we did not observe any significant difference across sexes, either in F0 or in F1 mice. Additionally, it is possible that the mechanism responsible for transmitting this information is related to, but independent of LC-NE altogether, given that F0 mice that had their LC inhibited showed no increased response after three weeks, while their offspring still did. This emphasizes the robustness of this novel phenotype, while also adding to the growing complexity of molecular mechanisms behind epigenetic inheritance of acquired phenotypes.

The coordination between increased numbers of OSNs and an increased odor-evoked noradrenergic response is particularly interesting in deciphering the inheritance of both phenotypes. We show that LC-NE activity is indeed important during learning to induce changes in the number of OSNs, but we also show that an increase in OSN number alone is neither necessary nor sufficient to induce noradrenergic responses. Given how the information from the OB would need to be relayed to the LC via another brain region, it is possible that one of those relays is a missing link connecting these phenotypes. The authors of the first study demonstrating neurogenesis as a unique form of plasticity in the olfactory system hypothesized about the possibility of a monoamine cell group as the modulator of these changes ^13^, potentially via the amygdala. Corroborating this hypothesis, studies have shown that the amygdala can gate olfactory information reaching the LC ^56^, and that switches in the circuits between the LC, the OB, and the amygdala are crucial in avoidance learning during development ^57,58^. Untangling the concerted activation of all three of these brain regions during parental conditioning, as well as in their naïve offspring, will be critical in advancing our understanding of how stress in one generation can lead to changes in the next one.

We initially set out to examine the functional importance of LC-NE signaling in our previously described heritable phenotype of increase in conditioned odor-responsive OSNs ^8^. Serendipitously, we discovered a novel phenotype, directly impacting the noradrenergic systems of naïve offspring of conditioned parents. While questions remain regarding both the mechanism responsible for the transmission of this information, and the neurobehavioral consequences of these facts, our study highlights the intricate and relevant role that neuromodulatory centers play in sensory adaptations, even across generations.

## MATERIALS AND METHODS

### Animals

All procedures were approved by the Columbia University Institutional Animal Care and Use under protocol #AABU3718. Dbh^cre^ (B6.Cg-*^Dbhtm3.2(cre)Pjen^*/J, #033951) were obtained from The Jackson Laboratory, and kept on a C57BL/6J (#000664) background ^59^. Dbh^cre^ mice were crossed with M71/Olfr151-IRES-tauGFP (#006676) to generate M71-GFP homozygous/Dbh^cre^ heterozygous mice. All mice were housed with a 12-hour light/12-hour dark cycle and fed ad libitum. Mice were group-housed unless behavioral or surgical procedures required single housing. Adult (> 8 weeks old) male and female mice were used for all experiments unless indicated otherwise.

### Viral injection

Mice received extended-release buprenorphine (Ethiqa XR, 3.25 mg/kg, subcutaneously) at least one hour before their surgery. The animals were then anesthetized with 5 % isoflurane, placed in a stereotaxic frame (Kopf Model 940), and injected locally with bupivacaine (McKesson, 2 mg/kg, subcutaneously) as the isoflurane was lowered to 2-3%. For fiber photometry experiments, mice were injected with 600 nL of AAV9-syn-GRAB_NE2h_ (AAVnerGene #YL003011) in their olfactory bulbs (A/P: 4.28, M/L: ± 1, D/V: -2.2) and 500 nL of AAV9-syn-FLEX-jGCaMP8f (Addgene #162379) in their locus coeruleus (A/P: -5.45, M/L: ± 0.85, D/V: -3.65) ^60^ using the programmable Nanoject III^®^ (Drummond Scientific Company). The glass pipette was left in place for an additional 5 minutes on each step to avoid backflow of the virus. To minimize any potential influence of one sensor on another, the olfactory bulb and locus coeruleus injections and implants were done contralaterally. Mice that underwent optogenetic silencing of their LC had either the opsin AAV1-hSyn1-SIO-eOPN3-mScarlet-WPRE (Addgene #125713) or the serotype control of AAV1-hSyn-DIO-EGFP (Addgene #50457) bilaterally (500 nL/side) injected. Mice were allowed 3-6 weeks to recover before either having tissue collected or photometry recordings done.

### Tissue clearing

Mice main olfactory epithelia (MOE) were cleared using an in-house protocol based on both the iDISCO+ and Adipo-Clear protocols ^61,62^. Mice were anesthetized with 5 % isoflurane and transcranially perfused with 1X PBS + 20 µg/mL of heparin followed by 4% paraformaldehyde (Electron Microscopy Sciences #15710-S) in 1X PBS. The extracted MOE were postfixed for 6 h at 4°C, and decalcified via ethylenediaminetetraacetic acid (EDTA, 0.5M) overnight at 4°C. The next day, samples were washed in 1X PBS (3x30 min) at room temperature (RT) and dehydrated in a stepwise manner with serial dilutions of methanol (MeOH, Sigma-Aldrich #322415) in B1n buffer ^62^, (20, 40, 60, 80% with 30 min/step). Samples were then washed twice in 100% MeOH and transferred to a new tube containing a 2:1 mixture of dichloromethane (DCM):MeOH where they were kept overnight at RT. The following day, samples were first washed in 100% DCM (2x1 h) followed by 100% MeOH (3x1 h), and bleached overnight at 4°C in 3% hydrogen peroxide in MeOH. The next day, samples were rehydrated gradually in MeOH:B1n (80, 60, 40, 20% with 30 min/step), switched to new 5 mL tubes and washed in B1n (1 h). Samples were then permeabilized in 5% DMSO/0.3 M Glycine/PTxWH (1 h followed by 2 h at RT) and incubated overnight in PTxWH. The following day, samples were placed in primary antibody diluted in PTxWH [1:1000 chicken anti-GFP (Aves Labs #GFP-1020)] and incubated at 37°C for 3 days. Samples were then washed at 37°C for 2 days in PTxWH (3x1 h on each day), and placed in secondary antibody [1:1000 goat anti-chicken IgY Alexa Fluor® 647 (ThermoFisher #A32933)], for 3 days. Samples were then washed at 37°C for 2 days in PTxWH (3x1 h on each day), followed by washing in 1X PBS at RT (3x30 min, then overnight). The next day, MOEs were embedded in 4 % agarose in PBS (Invitrogen, 16500100) and were gradually dehydrated in MeOH:H_2_O (20, 40, 60, 80% with 30 min/step, followed by 3x45 min in 100% MeOH), and placed in 2:1 DCM:MeOH overnight at RT; prior to dehydration. The next day, samples were washed in 100% DCM (1 h followed 4 h at RT) and finally cleared in 100% dibenzylether (DBE, Sigma-Aldrich, #33630) at RT protected from light. DBE was changed after 6 h and imaging was done at least 2 days after clearing.

### Light sheet imaging

Images for figures 2 and 3 were collected on a different system (SLICE, MBF Bioscience). Briefly, cleared MOE samples were mounted in fused quartz glass cuvettes (AirekaCells, #QG24200-4) submerged in DBE to maintain optical clarity. Images were acquired at 5X magnification, using dual opposing light sheets of 640 nm laser set to 20 %, with a 51ms exposure time and a digital gain of 500.

### Cell quantification

To quantify the average number of olfactory sensory neurons in the MOE, fixed-volume sampling cubes (900 µm)^3^ were placed across the turbinates in zone 1 of the MOE, spanning its anterior-to-posterior extent, using FIJI. Because partial tissue loss during MOE extraction produced variable tissue volumes across samples, the number of cubes analyzed per sample ranged from 2 to 8. Neurons within each cube were manually counted using Neurolucida360 software (MBF Bioscience), with the experimenter blind to group identity throughout quantification. To assess regional differences, cubes were additionally grouped into three anatomically defined areas of the MOE, ranging from most anterior to posterior (Fig. 2D). Average counts were calculated for each area and compared across experimental groups.

### Fiber implantation

Optic fibers threaded through ceramic ferrules (0.37 NA, 200 µm inner, 1.25 mm outer diameter) were cleaved at 2 mm of length for implants in the olfactory bulb, and 5 mm for implants in the locus coeruleus (MBF Bioscience). Mice that received injections of GCaMP8f and GRAB_NE2h_ also underwent implantations during the same surgery. Fibers in the olfactory bulb were implanted at the same coordinates as the injection, while the coordinates for the fibers in the locus coeruleus were adjusted to be implanted at a 10° angle (A/P: -5.45, M/L: ± 1.49, D/V: -3.71). The ferrules were then secured in place using a bone screw anchored to the skull, alongside Metabond® (Parkell) and dental cement (OrthoJet/Lang Dental). Histology was performed on each mouse that underwent fiber photometry to verify expression of virus and fiber placement. Mice that did not show viral expression or a fiber tract within 100-200 µm of the area of interest were excluded from the analysis.

### Immunohistochemistry

Mice were anesthetized with isoflurane and transcranially perfused with 1X PBS + 20 µg/mL of heparin followed by 4% paraformaldehyde (Electron Microscopy Sciences #15710-S) in 1X PBS. The skulls with the ferrule still attached were postfixed overnight at 4°C, and their brains dissected the next morning and postfixed again for another 6-12 h at 4°C. The next day, samples were washed 1X PBS (3x30 min) at RT and transferred to 30% sucrose for 3-4 days. Tissues were then vertically cut along the posterior margin of the bilateral cerebral cortex ^63^ and embedded in embedded in Optimum Cutting Temperature (OCT; Tissue Tek) for sectioning. Olfactory bulb sections (20 µm) were mounted directly on glass slides, then washed with PBS-T (0.1% Triton X100 in 1X PBS, 3x10 min at RT), blocked in 10% normal goat serum (Jackson ImmunoResearch #005-000-121), and incubated in primary antibody [1:1000 chicken anti-GFP (Aves Labs #GFP-1020) in 10% normal goat serum in PBS-T] overnight at 4°C. The following day slides were washed with PBS-T (3x10 min at RT) and incubated for 2 h at RT in secondary antibody [1:1000 goat anti-chicken IgY Alexa Fluor® 647 (ThermoFisher #A32933)], then washed again 1X PBS (3x10 min at RT) and finally incubated with 1:10,000 DAPI (Invitrogen, D1306), and then cover-slipped using Vectashield Plus mounting medium (Vector Labs #H-1900) and sealed with nail polish. Sections of the locus coeruleus underwent a similar procedure, only done in a free-floating manner, with 40 µm thick sections instead. Slides were imaged using an inverted SoRa-W1-Yokogawa spinning disk confocal microscope at 20X magnification using z-stacks.

### Fiber photometry recordings

*In vivo* recordings of GCaMP8f or GRAB_NE2h_ were done using the FP3002 photometry system (Neurophotometrics/MBF Bioscience). A custom branching patch cord (0.37 NA, Doric Lenses) was attached to the FP3002 and to the two ferrules on the mouse skull. An isosbestic signal was acquired using the 415 nm LED, with signal from either the calcium or noradrenaline sensor being acquired with the 470 nm LED. Recordings were sampled at 60 Hz (30 Hz per wavelength), with the excitation power calibrated to 50-60 µW using an external power meter. The recordings were paired with the software controlling the olfactory fear conditioning boxes and olfactometers via a TTL pulse adapter (Med Associates).

### Photometry data analysis

To quantify event-related fluctuations in either GCaMP8f or GRAB_NE2h_ signals, the raw data was first processed in a custom MATLAB code designed to first separate data per wavelength and region of interest (ROI, either GCaMP8f/locus coeruleus, or GRAB_NE2h_/olfactory bulb), align the events to the TTL pulses corresponding to the beginning of each trial, and discard the first minute of the recording. For both ROIs, a biexponential model was fit to the isosbestic signal, which was then scaled using a robust linear regression. The scaled fit was then used to normalize the 470 nm signal, yielding the ΔF/F (%) value. Normalized values were then aligned to the TTL pulses corresponding to a stimulus (either odor or shock) and averaged if needed. Post-hoc analysis was done to include only data from mice that showed a strong expression of the GCaMP8f, as well as a clear fiber tract near LC, and a response to the foot shock of at least 5 % ΔF/F. In the case of F1 mice, a single foot shock was used as an inclusion criterion to evaluate fiber placement near LC. The shock was not included in the analysis portion.

### Olfactory fear conditioning and odor re-exposure

Adult male and female mice were trained using the olfactory fear conditioning boxes and olfactometers from Med Associates. Prior to each batch of conditioning 10% v/v acetophenone (Sigma-Aldrich, #42163) was prepared in mineral oil (Fisher, #O121-1). Each day of either conditioning or re-exposure consisted of five trials of 10 seconds of odor exposure with 120 seconds of intertrial interval in which only pure mineral oil was flowing. During the three days of conditioning, paired mice had each odor presentation co-terminated with a 0.75mA foot shock, while unpaired mice had an additional 60 seconds between the odor presentation and the foot shock. During the re-exposure or exposure in naïve offspring, mice were exposed to the odor presentations in a similar fashion, with naïve offspring receiving a single foot shock 1 minute after the full experiment specifically to ensure good fiber placement in their locus coeruleus. Mice with a response below a ΔF/F (%) value of 5 were discarded.

### Optogenetic silencing of LC

To inhibit LC activity during olfactory fear conditioning, mice had either the inhibitory opsin eOPN3 or the control GFP injected bilaterally in their LC. The same mice had a unilateral injection of GRABNE2h in their OB to test the efficiency of the inhibition, and all injections were followed by fibers implanted as described above. At least three weeks following the surgery, mice were then conditioned as described above. Five seconds before the first odor, a TTL pulse was sent to the FP3002 photometry system, and a 1-2 mW 635nm laser was turned on (100 ms pulse, 5 Hz frequency). The laser remained on for the duration of the trial. Post-hoc analysis was done to include only data from mice that showed a strong expression of the opsin or control as well as a clear fiber tract near LC.

### Blood serum collection and corticosterone assay

All blood collected for hormonal assays was collected between 8:00-11:00 am, between 20-35 minutes following re-exposure to their conditioning odor, exposure in naïve offspring, or directly from their home cage in naïve controls. Mice were rapidly decapitated and their trunk blood collected in a pre-cooled tube, and centrifuged (1700 ×g, 15 min, 4°C) to separate serum. The collected serum was then frozen at -80°C until ready for the hormonal assay. Corticosterone levels were measured using the Corticosterone Enzyme Immunoassay Kit by Arbor Assays (K014-H1), which has a sensitivity threshold of 20.9 pg/mL. Following the kit’s protocol, samples were thawed, dissociated, and diluted 1:100 in the assay buffer. Both standards and samples were loaded in duplicates into the wells, followed by 1X assay buffer, DetectX® corticosterone conjugate, and DetectX® corticosterone antibody [except in the non-specific binding (NSB) wells]. The plate was then shaken at RT for 1 h and washed 4 times with 1X wash buffer. TMB substrate was then added to the wells, incubated for 30 min, and the reaction was quenched using the Stop Solution. The optical density of the samples and standards was then measured at 450 nm with a Varioskan™ LUX (ThermoFisher, # VL0000D0). Duplicates were averaged, and a four-parameter logistic curve (4PLC) was created to calculate the sample values.

## ACKNOWLEDGEMENTS

We would like to thank all the past and current members of the Marlin Lab for their feedback and support to this project. We deeply thank our colleagues and mentors, Dr. R. Axel, Dr. I. Abdus-Saboor, Dr. K. Dzirasa, Dr. K. Tye, and Dr. C. Denny for their thoughtful and insightful feedback. We are also thankful to Dr. M Farinella, and the Zuckerman Institute Platforms for Cellular Imaging, Advanced Instrumentation, and Virology, as well as Dr. S. Lomvardas. We also thank Dr. O. Hon, Dr. V. Pessino, and M. Fay at MBF for their technical support, and the many different scientists in the BlueSpot slack channel for their support and inspiration. We would like to thank A.M for her support.

## AUTHOR CONTRIBUTIONS

Conceptualization: T.A., B.J.M.; Methodology: T.A., C.P., B.J.M.; Investigation: T.A., C.P., B.J.M.; Visualization: T.A., C.P., B.J.M.; Funding Acquisition: T.A., B.J.M.; Project Administration: T.A., B.J.M.; Supervision: B.J.M.; Writing – original draft: T.A.; Writing – review & editing: T.A., C.P., B.J.M.

---

**Supplement Figure 1.**
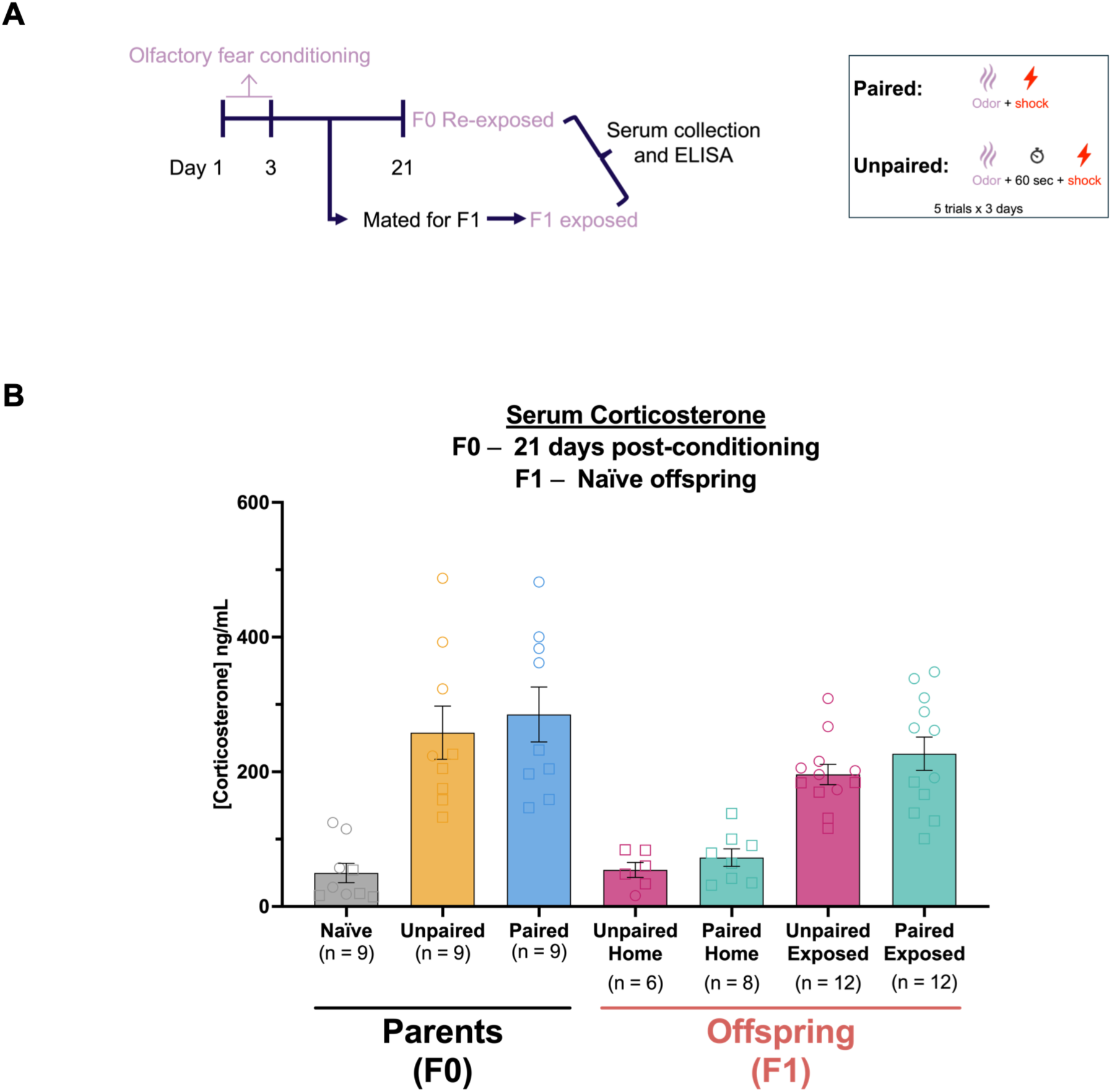
Circulating corticosterone does not reflect the increase in noradrenergic signaling in parents re-exposed to their conditioned odor, or in their offspring. A) Schematic of experimental design and timeline for collecting serum samples. B) Bar plot of the circulating concentration of corticosterone as measured by enzyme-linked immunosorbent assay (ELISA). In grey are naïve mice (F0) who were never exposed to either the conditioned odor or the foot shock. In orange are unpaired F0 (n = 9), and in blue paired F0 (n = 0), both 20-30 minutes following their re-exposure to the conditioned odor, three weeks following conditioning. In maroon or teal are F1 mice either home, i.e. not exposed to any odor, or 20-30 minutes following exposure to their parents’ conditioned odor. For all groups square symbols represent male mice, and circular symbols represent female mice.

**Supplement Figure 2.**
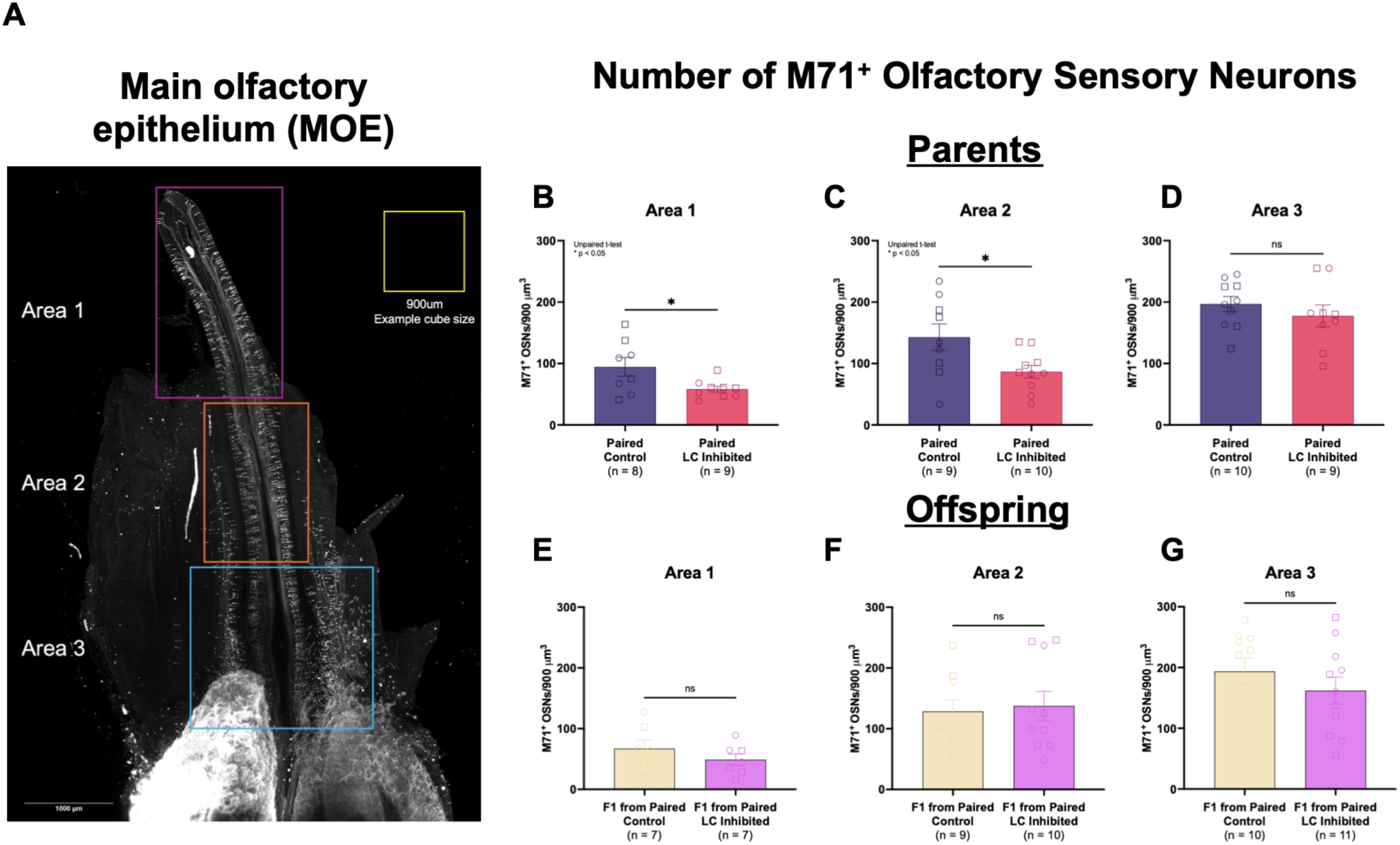
LC inhibition during parental conditioning alters the number of conditioned-odor-specific OSNs in a region-specific manner in F0, but it does not impact F1 numbers. A) Example image of a cleared main olfactory epithelium (MOE) imaged at 5X magnification on the SLICE (MBF Bioscience) light sheet microscope (647 nm, scale bar = 1000 µm). On the top right, the 900 µm square representing the counting volume, and across the anterior-posterior axis are highlighted the three distinct areas from where M71/Olfr151 olfactory sensory neurons (OSN) were counted. B-D) Number of conditioned-odor-specific OSNs in paired mice that had their LC-NE inhibited during olfactory fear conditioning, or Paired/Control mice, separated by their anterior-posterior areas. Significant differences were only found between groups only in areas 1 and 2 (student t-test, * p < 0.05 or ns, not significant). Square symbols represent male mice, and circles represent female mice. E-G) Number of conditioned-odor-specific OSNs in the naïve offspring of either Paired/LC inhibited or Paired/Control parents, separated by their anterior-posterior areas. No statistically significant differences were found. Square symbols represent male mice, and circles represent female mice.

